# Visualizing the Microtubule Cytoskeleton in Zebrafish Embryos and Oocytes by Immunofluorescence

**DOI:** 10.64898/2026.12.17.774615

**Authors:** Allison Marvin, Diya Surray, Mary C. Mullins

**Affiliations:** Department of Cell and Developmental Biology, University of Pennsylvania Perelman School of Medicine, Philadelphia, PA, United States

## Abstract

The dynamic instability of microtubules both necessitates and complicates the study of the microtubule cytoskeleton. This is especially true during maternal and early embryonic development, when the oocyte loses its centrosome, completes two meiotic divisions, followed by the centrosome being reconstituted in the zygote after fertilization, and the embryo then undergoing rapid mitoses in unusually large cells. Although live imaging of microtubules is essential for understanding microtubule dynamics, methods for live imaging can introduce artifacts in unstable systems, such as the oocyte and early embryo. Previous immunostaining protocols have limitations that require sample dissection or chemical stabilization of microtubules. We have developed a method for reliable immunostaining of microtubules from stage I oocytes to cleaving embryos that improves microtubule preservation and antibody penetration without the need for dissection or a stabilizing drug. Immunostaining remains a vital component for validating live microtubule imaging, as well as a critical tool for elucidating dynamics in highly unstable systems.

## 1 Introduction

The microtubule (MT) cytoskeleton is immensely dynamic and complex, especially during development. This complexity necessitates the careful study of MT dynamics across multiple modalities. The developing oocyte and embryo present challenges to MT studies, as exceptionally large cell sizes coupled with specialized cell divisions require unique cytoskeletal arrangements.

In metazoans, both meiotic divisions in the oocyte and egg ensue in the absence of centrosomes, which are eliminated during early oogenesis (1). In zebrafish, this elimination occurs in the earliest stage of oogenesis when the oocyte first arrests in prophase I (2, 3). During this elongated prophase, MTs play crucial roles in chromosomal pairing and animal-vegetal polarity (3–5). After growing in volume by a factor of over twenty thousand, the oocyte undergoes maturation. During oocyte maturation, meiosis resumes, the first meiotic division completes, and meiosis II begins, arresting in metaphase II. The oocyte is then ovulated as an egg and remains thus arrested until egg activation and fertilization (6). In zebrafish, egg activation and fertilization occur separately, facilitating the independent study of these two processes (7–9). As both these processes, along with oocyte maturation, are accompanied by changes to the MT cytoskeleton (7, 10–13), zebrafish represent a powerful tool to investigate MT dynamics.

Unique cytoskeletal programs also support early embryogenesis. After fertilization, one or two centrioles deposited by the sperm combine with maternally deposited peri-centriolar material to reconstitute the zygotic centrosome (14, 15). The exception among model species is rodents, where centrioles are generated *de novo* in early embryogenesis (16, 17). Conserved across models is the unusually large cells of early embryos. These large cells require unique MT asters and vast MT spindles to divide within the greater cytoplasmic volumes (18–21).

In zebrafish, MTs outside the developing embryo are also crucial for proper embryogenesis. MTs in the yolk cell function in translocating dorsal determinants from the vegetal pole towards the animal pole (22, 23). Before the first zygotic cell cleavage, laterally-oriented, polarized MTs form at the vegetal cortex, along which dorsal determinants are trafficked by kinesin motors (24, 25). By the 32-cell stage, the dorsal determinants then travel animally along longitudinal MTs (22, 26–28). Although the timing of transport and the requirement of longitudinal MTs have been well studied, the precise mechanism establishing the MT arrays and trafficking the dorsal determinant remains unknown.

Visualizing MT dynamics in live cells and organisms can provide key insights into cytoskeletal function and regulation, but the current tools can themselves impact MT dynamics. Vital dyes for MTs are often derivatives of Taxol, a MT-stabilizing drug (29). The documentation for these tools includes warnings to minimize dosage due to the MT-stabilizing effect. Genetic tools to label MTs in living cells and organisms can have the same drawbacks, as careful titration of the popular EMTB fusion reporter is needed to prevent mitotic defects (30) or in our experience, MT stabilization and artifacts (Supplementary Videos 1 and 2, compare to Figure 1A).

**Figure 1:**
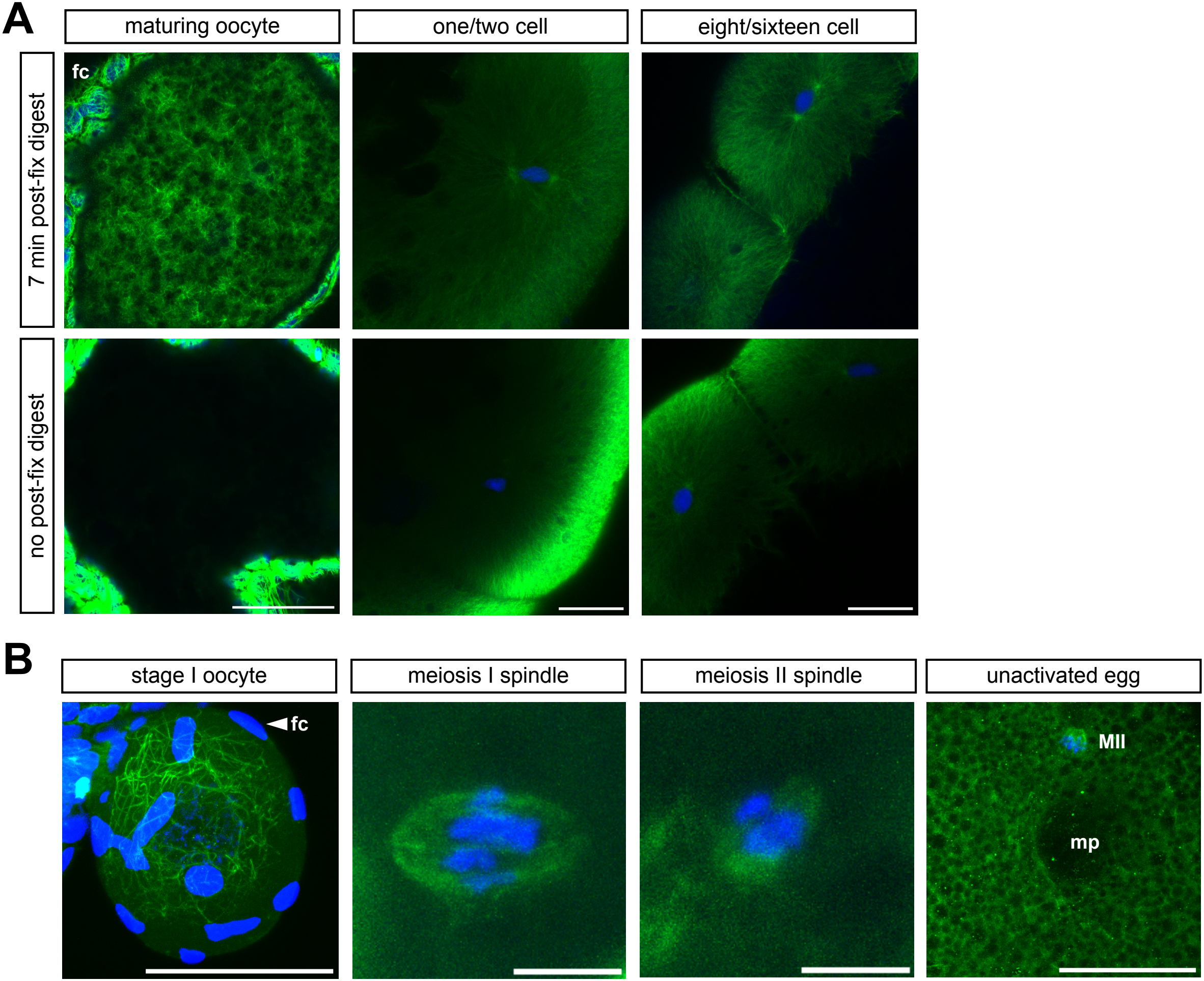
(**A**) Maturing oocytes, one to two cell stage embryos, and eight to sixteen cell stage embryos immunostained for alpha-tubulin (green) and DAPI (blue) with or without post-fix digestion. Maximum projection images for oocytes and one to two cell embryos, single Z slice for eight to sixteen cell embryos. For maturing oocytes, the follicle was cropped out from the most superficial Z slices using the “clear outside” function in ImageJ. fc, follicle cells. MII, meiosis II spindle. Scale bars = 50 μm. (**B**) Stage I oocyte, meiosis I spindle, meiosis II spindle, and unactivated egg cortex immunostained for alpha-tubulin (green) and DAPI (blue). Maximum projection images. fc, follicle cells. mp, micropyle. Scale bars for stage I oocyte and unactivated egg = 50 μm. Scale bars for meiotic spindles = 10 μm.

In zebrafish and other model organisms, the MT cytoskeleton of maturing oocytes is very sensitive to changes in MT stability. It was first observed in starfish decades ago that treating maturing oocytes with taxol induces large MT asters to form (31). These results have since been replicated in oocytes from rodents, pigs, frogs, and zebrafish (13, 32–35). These asters are now known to form by cytoplasmic dynein assembling stabilized MT polymers into asters (36). This sensitivity, combined with the MT-stabilizing effects of live reporters, creates a need for a robust fixed MT imaging protocol, which is not subject to these issues and is also important for verifying live MT-labelling imaging results to ensure no artifacts.

Currently, many MT immunostaining protocols exist, though we have found many to have significant limitations. In maturing oocytes, the surrounding follicle can impede antibody penetration, and in many cases, completely prevent staining. The follicle can be manually removed, but the careful removal of a monolayer of cells presents a bottleneck for obtaining a high sample size. In early embryos, the cytoplasmic volume and density also impede penetration. For reliable staining of early mitotic spindles, the yolk must be removed and the blastodiscs stained separately. To improve MT preservation, other protocols call for a low concentration of taxol in the fixative (37), but, as discussed, this may introduce artifacts in highly unstable systems. Thus, across early and maternal development, previous protocols require artificial MT stabilization or laborious manual dissections that destroy other parts of the sample that could otherwise be informative.

We have developed a method for reliable MT immunostaining in oocytes, eggs, and early embryos. This protocol is largely based on a previously published method (38), but we have modified several steps, added an additional post-fixation digestion to improve signal penetration, and provided more detailed information. There are several elements of this protocol that ensure high-quality MT preservation and staining: first, females sacrificed for oocyte collection are euthanized in tricaine rather than ice water to prevent cold-induced MT depolymerization. The MT fixative should be at room temperature for the same reason. Second, when possible, embryos should be dechorionated before fixation to allow for immediate contact with fixative. Third, the digestion with hyaluronidase and collagenases post-fixation greatly improves antibody penetration in oocytes and embryos (Figure 1A, Supplementary Videos 3 and 4). This step is essential for staining through the follicle cell layer in maturing oocytes. For embryos, this step improves penetration such that early mitotic spindles can be visualized without the need for yolk removal. In all, this protocol enables the visualization of the MT cytoskeleton across maternal development (Figure 1B).

## 2 Materials

### 2.1 Sample Collection: Embryos

1. E3 media.
2. Petri dishes, 100 mm.
3. Forceps #5.
4. Fine mesh strainer.
5. MT fixative (38) at room temperature (make fresh): 3.64 mL 1X PBS, 1.25 mL 16% PFA, 50 uL 0.5 M EGTA, 50 uL 25% glutaraldehyde, 10 uL Triton X-100.
6. Slotted plastic spoon.
7. Fire polished glass pipette with pipette bulb or pump.
8. 0.67 mL plastic Eppendorf tubes.

### 2.2 Sample Collection: Unactivated and Activated Eggs

1. Tricaine (Syncaine) stock solution (4 g/L): Dissolve 2 g of Syncaine in 489.5 mL of milliQ water. Bring to a final pH of 7.0-7.5 with approximately 10.5 mL of 1M Tris pH=9.
2. Tricaine anesthetic solution (96 mg/L): 2.4 mL of Tricaine stock solution, 97.6 mL of aquarium system water.
3. MT fixative, as in 2.1 above.
4. Slotted plastic spoon.
5. Fire polished glass pipette with pipette bulb or pump.
6. 0.67 mL plastic Eppendorf tubes.
7. Forceps #5.
8. Glass beaker, 200 mL.
9. Metal scoopula.
10. E3 media.
11. Paper towels.
12. MilliQ water.
13. Fish net.
14. Petri dishes, 100 mm.

### 2.3 Sample Collection: Maturing oocytes, adapted from (39)

1. Forceps #5.
2. Tricaine (Syncaine) stock solution (4 g/L): as in 2.2 above.
3. Tricaine euthanasia solution (192 mg/L): 2.4 mL of Tricaine stock solution, 47.6 mL of aquarium system water.
4. Fish net.
5. Glass beaker, 200 mL.
6. Razor blade.
7. Oocyte culture media (make fresh, pre-warm at 28°C for at least one hour): 45 mL of L-15 media, ~ 22 uL 5M NaOH (to pH=9, media should turn deep pink color), 250 mg bovine serum albumin, 250 uL of Antibiotic/Antimycotic, Gibco Cat # 15240096, fill to 50 mL with milliQ water.
8. Oocyte maturation media (make fresh): 1 mL oocyte culture media, 0.7 uL of 1 ug/mL of 17α-20β-dihydroxy-4 pregnen-3-one (DHP) for each dish to be matured.
9. Glass heated stage, Okolab (see **Note 1**).
10. Paper towels.
11. Flame polished glass pipette with pipette bulb or pump.
12. Petri dishes, 100 mm.
13. Petri dishes, 60 mm.
14. 1.5 mL plastic Eppendorf tubes.
15. 0.67 mL plastic Eppendorf tubes.
16. P1000 pipette and filter tips.
17. 1X PBS.
18. MT fixative, as in 2.1 above.

### 2.4 Sample Collection: Stage I-III Oocytes

1. Forceps #5.
2. Tricaine (Syncaine) stock solution (4 g/L): as in 2.2 above.
3. Tricaine euthanasia solution (192 mg/L), as in 2.3 above.
4. Fish net.
5. Glass beaker, 200 mL.
6. Razor blade.
7. L-15 media.
8. Paper towels.
9. Flame polished glass pipette with pipette bulb or pump.
10. Plastic Petri dishes, 100 mm.
11. Plastic Petri dishes, 60 mm.
12. 1.5 mL plastic Eppendorf tubes.
13. 0.67 mL plastic Eppendorf tubes.
14. P1000 pipette and filter tips.
15. 1X PBS.
16. Digestive media (optional, make fresh): 30 uL collagenase type I, Sigma Cat # C0130 (stock concentration = 100 mg/mL in milliQ water), 30 uL collagenase type II Sigma Cat # C6885 (stock concentration = 100 mg/mL in milliQ water), 53 uL hyaluronidase, Sigma Cat # H4272 (stock concentration = 30 mg/mL in milliQ water), 887 uL pre-warmed L-15 media.
17. MT fixative, as in 2.1 above.

### 2.5 Digestion, Dehydration, Quenching, and MT Immunostaining

1. Digestive media (make fresh): as above in 2.4.
2. 1X PBS.
3. Methanol.
4. 5 mg/mL NaBH4 stock solution (make fresh): 62.5 mg of NaBH4, fill to 12.5 mL with milliQ water.
5. 0.5 mg/mL NaBH4 dilution (make fresh): 500 uL of 5 mg/mL NaBH4 stock solution, fill to 5 mL with milliQ water.
6. PBSTx: 0.1% Triton X-100 in 1X PBS.
7. Block solution (make fresh, use within 1 week stored at 4°C): 100 mg of bovine serum albumin, bring to 10 mL with 1X PBS, 10 uL of Triton X-100.
8. T5168 Sigma anti-TUBA4A (TUBA1), mouse monoclonal antibody, clone B-5-1-2 (see **Note 2**).
9. Primary antibody staining solution: T5168 anti-tubulin antibody diluted 1:1000 in PBSTx; 500 uL for each tube to be stained.
10. Goat anti-mouse secondary antibody, Alexa Fluor 647, Cat # A-21235 (see **Note 3**).
11. Secondary antibody staining solution: goat anti-mouse 647 antibody diluted 1:500 in Block; 500 uL for each tube to be stained.

### 2.6 Mounting

1. 24×40 mm glass coverslips, no. 1.5, Fisherbrand Cat # 12-544-C.
2. Silicone Isolaters^TM^, 0.8 mm depth, 13 mm diameter well, Grace Bio-labs SKU 666507.
3. Vectashield with DAPI, Vector Labs SKU H-1200-10.
4. PBSTx: 0.1% Triton X-100 in 1X PBS.
5. Glass well plate.
6. Metal probe.
7. Fire-polished glass pipette with pipette bulb or pump.
8. P200 pipette with tips.
9. Opaque cardboard box for storage.

## 3 Methods

### 3.1 Sample Collection: Embryos

1. The day before sample collection, set up 4-5 mating pairs. Place one female and one male in mating containers, keeping the fish separated overnight.
2. The morning of collection, make MT fixative and tricaine solution.
3. Label and fill 0.67 mL Eppendorf tubes with 500 uL MT fixative.
4. Put male and female together in mating container and monitor closely.
5. After eggs are laid, allow pair to spawn for at least 1 further minute to ensure eggs are fertilized.
6. Transfer male and female to a fresh mating box.
7. Collect the embryos (we use a fine mesh plastic tea strainer), rinse gently with E3 media, and place embryos into a clean petri dish.
8. Manually dechorionate embryos with forceps under a dissecting scope. Dechorionating embryos before putting them in fixative leads to faster fixation and better MT preservation. (see **Note 4**).
9. At the desired timepoints, transfer embryos with a fire-polished glass pipette into 0.67 mL Eppendorf tubes containing 500 uL of room temperature MT fixative (see **Note 5**).
10. Gently invert tube such that embryos are not grouped at the bottom and place tubes on a rotator for 3 hours at room temperature.

### 3.2 Sample Collection: Extruding Unactivated and Activated Eggs from Females

1. The day before sample collection, place one female and male in separate compartments of a mating container to keep them separated overnight.
2. The morning of collection, make MT fixative and tricaine solution.
3. Label and fill 0.67 mL Eppendorf tubes with 500 uL of room temperature MT fixative.
4. Prepare the collection area in the zebrafish facility: gather a new plastic petri dish, a dry paper towel, a paper towel soaked in ultrapure water, a squirt bottle of E3 media, a 200 mL beaker containing tricaine solution, a clean metal scoopula, and a slotted plastic spoon. Have tubes of fixative at the ready.
5. Put the male and female together in the mating container and monitor closely (see **Note 6**).
6. When the male begins to chase the female, remove the female and transfer her to the beaker of tricaine solution (see **Note 7**).
7. Once the female is stationary, gently pick up the female with a plastic spoon and place her on the dry paper towel. Flip the female to dry the other side.
8. Place the female on its side in a clean petri dish.
9. Dampen a gloved finger using the paper towel soaked in ultrapure water, then use the gloved finger to gently push along the belly, applying pressure by slightly rocking from anterior to posterior. It may take several passes to extrude the eggs from the female.
10. To collect unactivated eggs, transfer extruded eggs with the clean metal scoopula directly into a tube of fixative (see **Notes 8 and 9**).
11. To collect activated eggs, use the scoopula to transfer eggs to a petri dish. Use E3 to gently flush the eggs away from the scoopula (we use a squirt bottle of E3) and then flood the plate with E3, which activates the eggs. Transfer activated eggs to Eppendorf tubes containing fixative using a flame-polished glass pipette at desired timepoints.
12. Within the first hour of fixation, dechorionate eggs. Transfer eggs to a glass well dish containing fixative, dechorionate using forceps, and transfer back to original tube of fixative.
13. Fix eggs for 2-3 hours at room temperature on a rotator.

### 3.3 Sample Collection: Maturing oocytes, adapted from (39)

1. To maximize stage IV oocyte collection, breed females several days before planned dissection and keep the females that laid eggs in single housing tanks. The exact number of days can depend on the amount of food and the frequency of natural breeding in the home tank. In our facility, females were bred between 3-6 days before collection. The fish should be fed at least once per day.
2. After the morning feeding on the day of sample collection, remove females from the isolated tanks and transfer to a working bench.
3. Make oocyte culture media and warm in 28°C incubator.
4. Place 50 mL of tricaine (Syncaine) solution in a 200 mL beaker.
5. Prepare dissection area: attach glass heated stage to dissection scope. Pour PBS into plastic petri dish and place on microscope heated stage to warm. Place lid of petri dish next to the microscope and obtain a new razor blade. Fold a paper towel and place it underneath the petri dish lid.
6. Euthanize the fish by transferring a female to tricaine solution using a net. Leave the fish in tricaine solution until gill movements cease, typically 10 minutes.
7. Lift the fish out of the beaker using forceps to grip the base of the tail.
8. Gently dab the sides of the fish on a paper towel to remove excess system water.
9. Place fish on its side in the petri dish lid.
10. Decapitate the fish by swiftly pressing a new razor blade just behind the opercular cap (Figure 2A).
11. Remove the tail with another swift press of the blade between the pelvic and anal fins.
12. Transfer the trunk of the fish using forceps to the dish of warm PBS on a glass heated stage.
13. Use a spring scissors or two pairs of forceps to make processive tears to open the belly of the fish (see **Note 10**).
14. Remove the digestive system, being careful to detach the end of the digestive tract from the reproductive tract.
15. Spread the body cavity open with one pair of forceps and pinch off any attachments between the ovaries and connective tissue with the other pair of forceps.
16. Close one pair of forceps and use them to scoop the ovaries out of the body cavity.
17. Quickly clean off most connective tissue and fat droplets.
18. Transfer to a 1.5mL Eppendorf tube of 1 mL pre-warmed oocyte culture media using forceps to grip remaining connective tissue or cluster of younger stage oocytes.
19. For maturing oocytes, and especially for maturing oocytes that will be microinjected, manual dissociation is recommended (see **Note 11**). Gently pipette the culture media up and down using a P1000 pipette with a filter tip set to 300 uL, taking care not to aspirate the ovaries into the pipette tip. The jet of liquid should be used to carefully but forcefully dissociate the stage IV oocytes from the rest of the ovary. For ovaries with optimal numbers of stage IV oocytes, they should begin to dissociate within 10 pulses. If media becomes very cloudy, this many indicate that several yolk-containing oocytes ruptured in dissection or dissociation. Replace with fresh media before proceeding (see **Notes 12 and 13**).
20. Once most stage IV oocytes are free from the ovary, use a P1000 pipette to carefully transfer oocytes to a clean 60 mm petri dish containing 6 mL of warm oocyte culture media. This can also be done with a glass pipette, but care should be taken while transferring 100+ oocytes at once with the glass pipette to avoid clogging the smaller opening. Remaining clumps of ovary can also be carefully transferred with a pipette for further dissection.
21. Under a microscope, assess the oocyte stages and quality (Figure 2B). Stage IVs and late stage IIIs will be fully grown (~690 um) and opaque with a central or slightly asymmetric germinal vesicle (GV)/nucleus. Light settings may need to be adjusted on the microscope to see the GV. Any fully grown but transparent (or partially so) oocytes should not be used for maturation, as these have already matured or begun to mature.
22. Move fully grown immature oocytes to a clean plate containing 6 mL of oocyte culture media. Split oocytes by female/genotype or condition into separate plates. At this point, oocytes can be injected with mRNA or treated with various drugs. If injecting mRNA, oocytes should be incubated for at least 2-3 hours to allow for translation.
23. Prepare hormone solution. Note that hormone may lose potency in as little as 6-8 months. If oocytes do not mature in sync, new hormone may be needed.
24. Add 1 mL of oocyte maturation media to each plate of immature oocytes and swirl the plates to mix.
25. At desired maturation timepoints, transfer oocytes with a fire-polished glass pipette into labeled 0.67 mL Eppendorf tubes containing 500 uL of room temperature MT fixative. If oocytes are properly maturing, they will transition from opaque to translucent (Figure 2C).
26. Gently invert tube such that oocytes are not grouped at the bottom and put tubes on rotator for 2 hours at room temperature.

**Figure 2:**
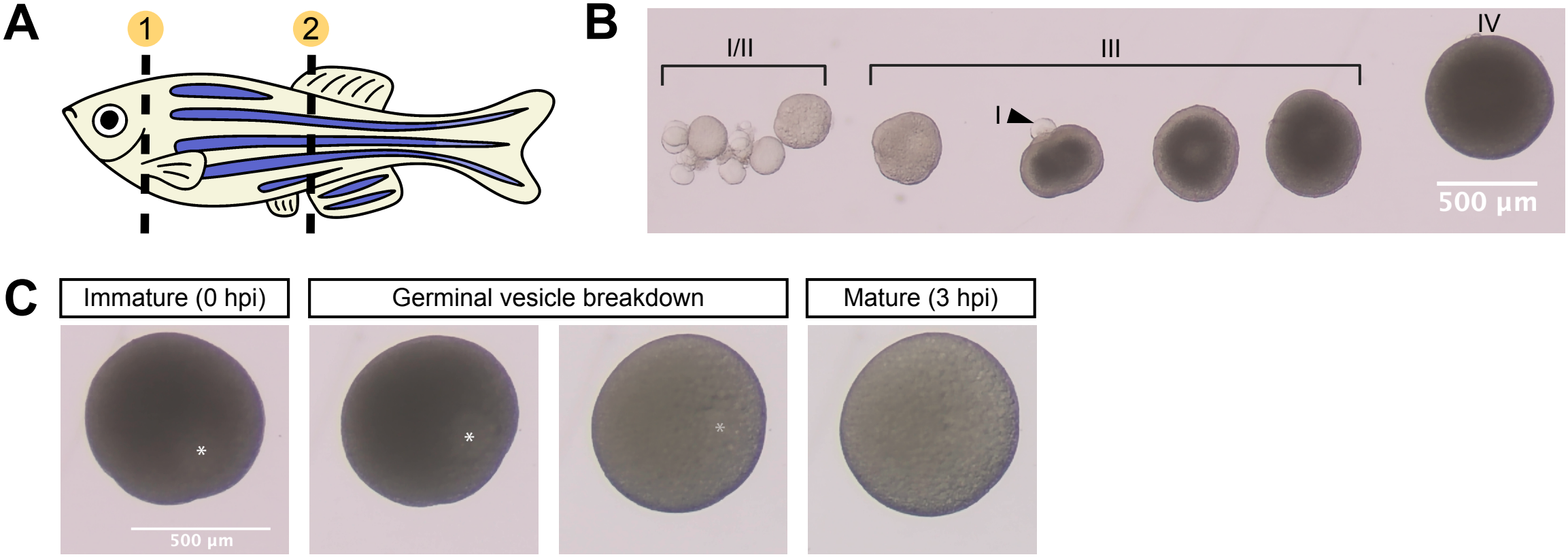
(**A**) Diagram of adult female zebrafish with dashed lines to indicate cut sites after euthanizing in tricaine. (**B**) Stages of oocytes found in adult ovaries. Stages I/II are typically found together in cysts or clumps. Some may remain attached to later stage oocytes (arrowhead). Stages III and IV are isolated after manual dissociation. Stage IV oocytes are over 600 μm in diameter with a slightly asymmetric germinal vesicle. (**C**) Still images from a 3 hour timelapse of a maturing oocyte. Germinal vesicle is marked with an asterisk.

### 3.4 Sample Collection: Stage I-III Oocytes

1. Isolate females from other fish the day before sample collection. This leads to better ovary quality, as females do not receive hormonal cues from males to mature oocytes and ovulate eggs (see **Note 14**).
2. On the day of sample collection, bring females from the zebrafish facility to a workbench with a dissecting microscope.
3. Warm a 50 mL conical tube of L-15 media in a 28°C incubator.
4. Prepare euthanasia solution, euthanize fish, and dissect ovaries as in 3.3, steps 4-17.
5. Dissociate oocytes manually or enzymatically. Do not enzymatically dissociate oocytes that will be microinjected, as digested oocytes are more prone to lyse.

a. To manually dissociate oocytes, use two pairs of forceps to rip the ovaries into smaller clumps of stage I/II oocytes (if desired) or transfer ovaries using forceps to a 1.5 mL Eppendorf tube containing 1 mL L-15 media. Gently pipette up and down using a P1000 pipette with a filter tip set to 300 uL, taking care not to aspirate the ovaries into the pipette tip. This will separate late stage III/stage IV oocytes from the rest of the ovary (if desired).
b. To enzymatically dissociate oocytes as previously published (2), transfer ovaries to a 1.5 mL Eppendorf tube containing at least 500 uL of digestive media. Gently pipette up and down using a P200 pipette with a filter tip set to 200 uL, taking care not to aspirate the ovaries into the pipette tip. Continue mixing until most oocytes are dissociated, for a maximum of 10 mins. Rinse 3X with L-15 media.
6. Carefully transfer oocytes to a clean 60 mm dish containing 6 mL of warm L-15 media using a P1000 pipette. Clumps of oocytes can also be carefully transferred with the pipette.
7. Transfer desired oocytes with a fire-polished glass pipette into labeled 0.67 mL Eppendorf tubes containing 500 uL of room temperature MT fixative.
8. Gently invert tube such that oocytes are not grouped at the very bottom and put tubes on rotator for 2 hours at room temperature.

### 3.5 Digestion, Dehydration, Quenching, and MT Immunostaining

1. Once samples are fixed, remove as much fixative as possible and add at least 130 uL of digestive media (see **Note 15**).
2. Incubate tubes on their side at room temperature for 7 minutes, rolling tubes over every 1-2 minutes (see **Note 16**).
3. Remove as much digestive media as possible and add 500 uL of fixative.
4. Incubate for at least 1 minute to inactivate enzymes.
5. Remove fixative and rinse 3X in PBS (see **Note 17**).
6. Rinse 3X in 100% methanol.
7. Dehydrate samples in 100% methanol at least overnight at −20°C (see **Note 18**).
8. Rehydrate samples in a series containing 75% methanol, 50% methanol, and 25% methanol in PBS, incubating for 3 minutes at each step (see **Note 19**).
9. Rinse 3X in PBS (see **Note 17**).
10. Add 250 uL of 0.5 mg/mL NaBH_4_ and incubate for 15 minutes at room temperature. This step quenches the glutaraldehyde used in the fixative. Note that the NaBH_4_ will react with water to produce H_2_ gas, causing bubbles to form in the tube. The PBSTx will remove these bubbles in the next step. (see **Note 20**).
11. Add 250 uL of PBSTx to each tube.
12. Gently tap each tube on the counter to loosen bubbles before removing liquid.
13. Rinse 3X in PBSTx.
14. Add 500 uL of Block solution.
15. Gently invert tube such that oocytes are not grouped at the bottom and place tubes on a rotator for 4 hours at room temperature.
16. Remove Block solution.
17. Add 500 uL of primary antibody staining solution.
18. Gently invert tubes such that oocytes are not grouped at the bottom and place tubes on a rotator overnight at 4°C.
19. Rinse 2X in PBSTx.
20. Gently invert tube such that oocytes are not grouped at the bottom and place tubes on a rotator for 10 minutes at room temperature.
21. Rinse 2X in PBSTx.
22. Add 500 uL of secondary antibody staining solution.
23. Wrap tubes in aluminum foil to protect from light.
24. Gently invert tubes such that oocytes are not grouped at the bottom and place tubes on a rotator overnight at 4°C.
25. Rinse 4X in PBSTx.
26. Store tubes at room temperature protected from light while mounting.

### 3.6 Mounting

1. Label a 24×40 mm coverslip for each condition.
2. Gently press a silicone spacer into the center of each labeled coverslip (this will henceforth be referred to as a slide).
3. Pre-fill a glass well plate with one well containing 200 uL of 30% Vectashield with DAPI in PBSTx and another containing 200 uL of 60% Vectashield with DAPI in PBSTx.
4. Add ~50-80 uL of 100% Vectashield into the well created by the circular spacer on the slide.
5. Transfer samples from the PBSTx tube to the 30% Vectashield well using a flame polished glass pipette (see **Note 21**).
6. Use a metal probe to swirl the liquid.
7. Allow samples to settle in the well for 2-3 minutes before transferring to the 60% Vectashield well.
8. Use a metal probe to swirl the liquid.
9. Allow samples to settle in the well for 2-3 minutes before transferring them to the bead of Vectashield on the slide.
10. Distribute the liquid to the sides of the spacer using a metal probe.
11. Samples can be oriented for imaging, though some movement will occur in the next step. If specific orientations are desired, it is recommended to mount enough samples to ensure some are in the correct orientation.
12. Add or remove Vectashield until, when the slide is viewed from the side, there is only a very slight bolus of mountant.
13. Align one corner of another 24×40 coverslip to the slide and place a gloved finger supporting the opposite corner.
14. Lower the slide at an angle and then firmly press the coverslip into place. If there was too much Vectashield, some will be extruded on the sides of the slide. This can be wiped up with a Kimwipe. If there was too little Vectashield or if the coverslip was not lowered at a steep enough angle, there may be bubbles in the well. These largely do not affect imaging if samples are sufficiently far from the bubbles.
15. Keep slides in the dark at room temperature for up to 3-4 hours, or store at 4°C for up to a week. Signal may diminish after a few days, so it is recommended to mount the same day of imaging if possible.
16. Image samples. Because the ‘slides’ are actually double coverslips, they can be imaged from either side for maximal sample coverage.
17. Process images. For oocytes, the follicle can be manually cropped out of the most superficial Z slices in order to project all Z slices and visualize the oocyte cortex (Figure 1A, Supplementary Video 5).

## 4 Notes

1. The glass heated stage will keep oocytes at 28°C (we place a cardboard box on top of the stage and cover it with a lid or foil to trap heat and protect any light-sensitive labels—the exact temperature settings may need to be calibrated to ensure oocytes are at 28°C). This is convenient to check on or to collect oocytes for fixation or to take brightfield timelapses of maturation, but oocytes could also be stored in a 28°C incubator.
2. When receiving this antibody, it is vital to first spin down the tube. Much of the product sticks to the inside of the cap upon shipment. Store in ≥5 uL single use aliquots at −20°C.
3. Other anti-mouse secondary antibodies will also work, but this one has consistently worked well in our hands.
4. Manual dechorionation is extremely difficult before 10 minutes post-fertilization (mpf), when the chorion has barely separated from the embryo surface. If timepoints after 10 mpf are desired, it is recommended to wait until then to start manually dechorionating. If desired timepoints occur at or before 10 mpf, it is recommended to place embryos in fixative and dechorionate them while in fixative.
5. Dechorionated embryos are very fragile and will stick to plastic dishes, transfer pipettes, and pipette tips. Embryos will not stick to glass Petri dishes or flame polished glass pipettes. To flame polish, hold glass pipette in a Bunsen burner flame for 1-2 seconds at a time until the edges are rounded and no longer sharp. Once embryos are in fixative, the Triton X-100 detergent will prevent them from sticking to the sides of the plastic tube.
6. This step is not strictly necessary, but we have found eggs are more readily extruded when the female is prepared to mate naturally.
7. Males may begin to chase females in as little as a few seconds, so be prepared to remove the female quickly.
8. A good collection of eggs will be yellow and translucent, whereas a poor collection of eggs will be white and cloudy.
9. Eggs will begin activating immediately upon contact with water, so care should be taken to minimize exposure to liquid if unactivated eggs are desired. Alternatively, eggs can be collected in Hank’s solution to prevent them from activating, but if eggs are quickly put into fixative, eggs will largely remain unactivated.
10. If many translucent oocytes spill out of the body cavity at this point, the females had too much time post-breeding and the oocytes have already matured/ovulated into eggs. In this case, the dissection can still proceed, but it is unlikely that a sufficient number of stage IV oocytes will be obtained from that female. To prevent this, next time collect females for dissection one day earlier after breeding, i.e. if a female 5 days post breeding produced mostly stage V oocytes, try dissecting females at 4 days post breeding.
11. We have previously published a method for isolating early-stage oocytes with hyaluronidase and collagenases (2). This protocol is ideal for collecting large numbers of early-stage oocytes for subsequent bulk analysis, but we do not recommend using enzymatic dissociation in parallel with microinjecting. Enzymatic dissociation followed by microinjection damages the follicle and often leads to oocyte lysis.
12. Stage IV oocytes will be the largest oocytes present in the ovary (~690 μm) that are still opaque. Oocytes are more readily staged once they have been dissociated and placed into a separate dish under a microscope.
13. If the media becomes very cloudy, this may indicate the liquid was pipetted too forcefully and several yolk-containing oocytes ruptured. This is more likely to happen when oocytes are aspirated into the pipette tip and forcefully expelled. The jet of media alone should be sufficient to dissociate late-stage oocytes. The collection can still be used, but it is recommended to remove most of the media from the tube and replace it with fresh media before transferring to the clean dish.
14. Either juvenile fish or adult females can be dissected. Juveniles, as our lab has published (2), when at the correct standard length, will all contain ovaries. These ovaries will be enriched for stage I oocytes. Ovaries from adult females will contain oocytes of all stages (with the exception of stage IV, which may be entirely absent unless females are bred and isolated as discussed above).
15. This step is essential in maturing oocytes and greatly improves the antibody penetration in early embryos.
16. The duration of digestion can be adjusted according to sample type and desired depth of imaging.
17. Without detergent, the samples will become progressively “stickier” and may stick to the sides of the tube or the pipette tip if the liquid is dispensed too forcefully.
18. Samples can be stored in methanol at −20°C for several weeks.
19. During these incubation periods, make fresh stock NaBH_4_ and dilute to the working concentration. NaBH_4_ reacts with water, including moisture in the air. Thus, measuring exact quantities can be difficult. The stock solution and subsequent dilution were implemented to allow for the most accurate measurement while minimizing waste.
20. During this incubation period, make fresh Block solution.
21. Fixed and stained samples are brittle, and using plastic transfer pipettes may cause damage. A flame-polished glass pipette connected to a pipette pump will offer the most control while maintaining sample integrity.

Imaging files have been uploaded to Zenodo (10.5281/zenodo.25253000).

## Acknowledgements

This work was supported by NIH Grant F31HD116433 (to A.M.), NIH Grant T32HD083185 (to A.M.), NIH Grant R35GM131908 (to M.C.M), and NIH Grant R21HD116483 (to M.C.M.). We also thank the University of Pennsylvania Department of Cell and Developmental Biology Microscopy Core, specifically the core director, Andrea Stout, as well as AJ Lucy, for technical support in the use of the Zeiss LSM 880 confocal microscope.

## Notes

### Competing Interest Statement

The authors have declared no competing interest.

