## Supplemental Video Legends for "Visualizing the Microtubule Cytoskeleton in Zebrafish Embryos and Oocytes by Immunofluorescence"

Supplementary Video 1: Maturing oocyte injected with 240 pg of mRNA encoding EMTB-mScarlet3. Timestamp indicates minutes post maturation induction with hormone. Scale bar = 100 μm.

Supplementary Video 2: Maturing oocyte injected with 480 pg of mRNA encoding EMTB-mScarlet3. Timestamp indicates minutes post maturation induction with hormone. Scale bar = 100 μm.

Supplementary Video 3: Cleaving one-cell stage embryos from the same clutch, fixed at the same time, with no post-fixation digest or with a 7-minute post-fixation digest, then stained for DAPI (blue) and alpha-tubulin (green).

Supplementary Video 4: 8-cell stage embryos from the same clutch, fixed at the same time, with no post-fixation digest or with a 7-minute post-fixation digest, then stained for DAPI (blue) and alpha-tubulin (green).). Scale bar = 50 μm.

Supplementary Video 5: Maturing oocyte stained for alpha-tubulin (green). The left side shows the cropped stack used to make the maximum intensity projection shown in Figure 1A, while the right side shows the original image file. Cropping of multiple z slices was performed to remove the follicle cells, which otherwise would obscure the oocyte microtubule staining. To crop out the follicle cells, the oocyte cortex was outlined using the “Freehand Selection” tool in ImageJ, followed by the “Clear Outside” command on each slice. Scale bar = 50 μm.
